# MC4R Deficiency Unmasks HDAC6-Mediated Electrophysiological and Transcriptional Remodeling in Obesity-Induced Atrial Fibrillation

**DOI:** 10.64898/2026.12.17.771683

**Authors:** Arvind Sridhar, Jaime DeSantiago, Mahmud Arif Pavel, Hanna Chen, Abhinaya Baskaran, Asia Owais, Miles Barney, Jordan Jousma, Dhavamani Sugasini, Liang Hong, Mark McCauley, Sang-Ging Ong, Dawood Darbar

## Abstract

Obesity is a major risk factor for atrial fibrillation (AF), yet the electrophysiological mechanisms linking genetic susceptibility and acquired metabolic stress remain poorly understood. Melanocortin-4 receptor (MC4R) mutations are the most common monogenic cause of early-onset obesity. Here, we show that MC4R deficiency interacts synergistically with high-fat diet (HFD)-induced metabolic stress to promote atrial electrical remodeling and AF. Compared with controls, HFD-fed *Mc4r*-knockout (*Mc4r*-KO) mice exhibited markedly increased AF inducibility and burden, accompanied by significant reductions in L-type calcium and sodium currents. Transcriptomic profiling revealed coordinated suppression of calcium-signaling and phosphoinositide 3-kinase–Akt pathways, together with predicted activation of histone deacetylase 6 (HDAC6), a cytoplasmic deacetylase that regulates microtubule stability and calcium homeostasis. These findings support a two-hit model in which MC4R deficiency primes the atrial substrate, whereas HFD exposure induces an HDAC6-dependent arrhythmogenic phenotype. Consistent with this model, pharmacologic HDAC6 inhibition with tubastatin A significantly reduced AF burden in diet-induced obese *Mc4r*-KO mice in vivo. Collectively, our findings identify HDAC6 as a mechanistic link between metabolic stress and atrial electrophysiological remodeling and suggest that HDAC6 inhibition may represent a novel therapeutic strategy for obesity-related AF.

## Introduction

Atrial fibrillation (AF), the most common sustained cardiac arrhythmia, is associated with increased risk of stroke, heart failure, and mortality.^1^ As the global obesity epidemic intensifies, the burden of AF continues to rise, with obesity now recognized as an independent risk factor for its development.^2–6^ Epidemiological studies have shown that excess adiposity confers approximately a 50% increased risk of incident AF, and up to one in five new AF cases may be attributable to elevated body mass index (BMI).^4, 5^ Both clinical and experimental data have linked obesity to atrial structural and electrophysiological (EP) remodeling characterized by left atrial enlargement, interstitial fibrosis, conduction slowing, and impaired ion channel expression.^6, 7^ Collectively, these changes promote a reentrant substrate for arrhythmias. In addition, neurohormonal alterations and obesity-related comorbidities such as hypertension, obstructive sleep apnea, and systemic inflammation further exacerbate atrial remodeling.^3,8^ Importantly, weight reduction has been shown to reduce the AF burden and partially reverse adverse atrial remodeling, underscoring the need to elucidate the molecular mechanisms linking obesity to AF.^9^

Obesity exacerbates oxidative stress, a key driver of atrial remodeling and arrhythmogenesis.^10^ We previously reported that increased fatty acid (FA) availability and metabolic overload in obesity enhance reactive oxygen species (ROS) production through cytosolic and mitochondrial pathways including NADPH oxidases, particularly NOX2, and inflammatory mediators.^7, 11^ The resulting oxidative damage disrupts calcium homeostasis, alters ion channel expression, and impairs protein function, collectively fostering an arrhythmogenic substrate.^7, 11^ Although broad-spectrum antioxidant therapies have shown limited clinical efficacy, likely due to non-specific mechanisms, targeted inhibition of ROS sources such as NOX2 has yielded promising results in preclinical AF models.^7, 11^ However, the downstream molecular pathways linking oxidative stress to EP remodeling in obesity remain poorly defined.

Most mechanistic studies of obesity-related AF have focused on models of diet-induced obesity (DIO), while the contribution of genetic forms of obesity to AF pathogenesis remains largely unexplored.^12^ Among these, mutations in the melanocortin-4 receptor (MC4R), a hypothalamic G-protein-coupled receptor that regulates energy homeostasis, represent one of the best-characterized causes of monogenic obesity.^13^ MC4R deficiency is the most common cause of monogenic early-onset obesity in humans, and *Mc4r* knockout (*Mc4r*-KO) mice recapitulate key features of this condition, including severe obesity, hyperphagia, and reduced sympathetic tone.^13–15^ In the only cardiac study reported to date, *Mc4r*-KO mice developed left ventricular dilation and systolic dysfunction, despite having lower systemic blood pressure (BP) compared to wild-type controls,^16^ suggesting that MC4R contributes to cardiac structural and functional integrity independently of its effects on adiposity.^16^

Emerging evidence implicates epigenetic and cytoskeletal modulators in AF pathogenesis. Among these, histone deacetylase 6 (HDAC6), a primarily cytosolic enzyme that deacetylates non-histone targets such as α-tubulin, has gained prominence for its roles in protein trafficking, microtubule stability, and calcium handling.^17, 18, 19^ In rapid atrial pacing models, HDAC6 activation disrupted microtubule integrity, reduced L-type calcium current (*I*_Ca,L_), and shortened atrial action potentials (APDs), whereas selective inhibition with tubastatin A restored calcium homeostasis and reduced AF vulnerability.^18, 19^ Consistently, atrial tissue from patients with chronic AF shows elevated HDAC6 activity and reduced tubulin acetylation.^18, 19^ Beyond arrhythmias, HDAC6 contributes to broader cardiac remodeling: its inhibition reverses diastolic dysfunction and fibrosis in heart failure with preserved ejection fraction (HFpEF) and protects against ischemia-induced contractile impairment.^20, 21, 22^ Collectively, these findings identify HDAC6 as a central mediator linking cytoskeletal remodeling, calcium dysregulation, and profibrotic signaling across cardiac disease states, including AF.

Although HDAC6 has been implicated in electrical remodeling during AF, its role in obesity remains unclear. High-fat feeding and metabolic stress modulate HDAC6 signaling in adipose and hepatic tissues, influencing leptin sensitivity and inflammation^23, 24^ but whether similar mechanisms affect the atrial myocardium under metabolic overload is unknown. Furthermore, the interplay between genetic susceptibility and acquired metabolic stress, two converging risk factors in AF, has not been systematically explored. In this study, we combined murine models of obesity, including DIO, *Mc4r*-KO, and a novel dual-hit *Mc4r*-KO + HFD model, to investigate how metabolic stress influences atrial structure and function in genetic obesity. We assessed EP remodeling, calcium handling, and gene expression to determine whether HDAC6 serves as a common downstream mediator of obesity-induced AF. Collectively, these findings identify HDAC6 as a central integrator of metabolic and EP stress in the obese atrium and a promising therapeutic target for obesity-related AF.

## Results

### Increased AF burden in DIO *Mc4r*-KO mice is associated with diastolic dysfunction and atrial dilation

To investigate the impact of combined genetic and dietary obesity on atrial arrhythmogenesis, we performed transesophageal (TE) pacing in standard chow-fed *Mc4r*-KO and HFD-fed DIO *Mc4r*-KO mice. Compared to both Control and *Mc4r*-KO mice, DIO *Mc4r*-KO mice demonstrated a significantly greater AF burden (Figure 1A, B), indicating a synergistic effect of metabolic stress on a genetically predisposed background. Echocardiographic analysis revealed a stepwise increase in diastolic dysfunction across groups, with elevated mitral valve E/E′ ratios in both *Mc4r*-KO and DIO *Mc4r*-KO mice relative to Control (Figure 2C). Left atrial (LA) dilation was evident in both *Mc4r*-KO and DIO *Mc4r*-KO mice relative to Control (Figure 2B). These findings suggest that *Mc4r* deficiency alone is sufficient to induce atrial structural changes and diastolic dysfunction, but HFD feeding provides an additive effect of dietary obesity on cardiac remodeling.

**Figure 1.**
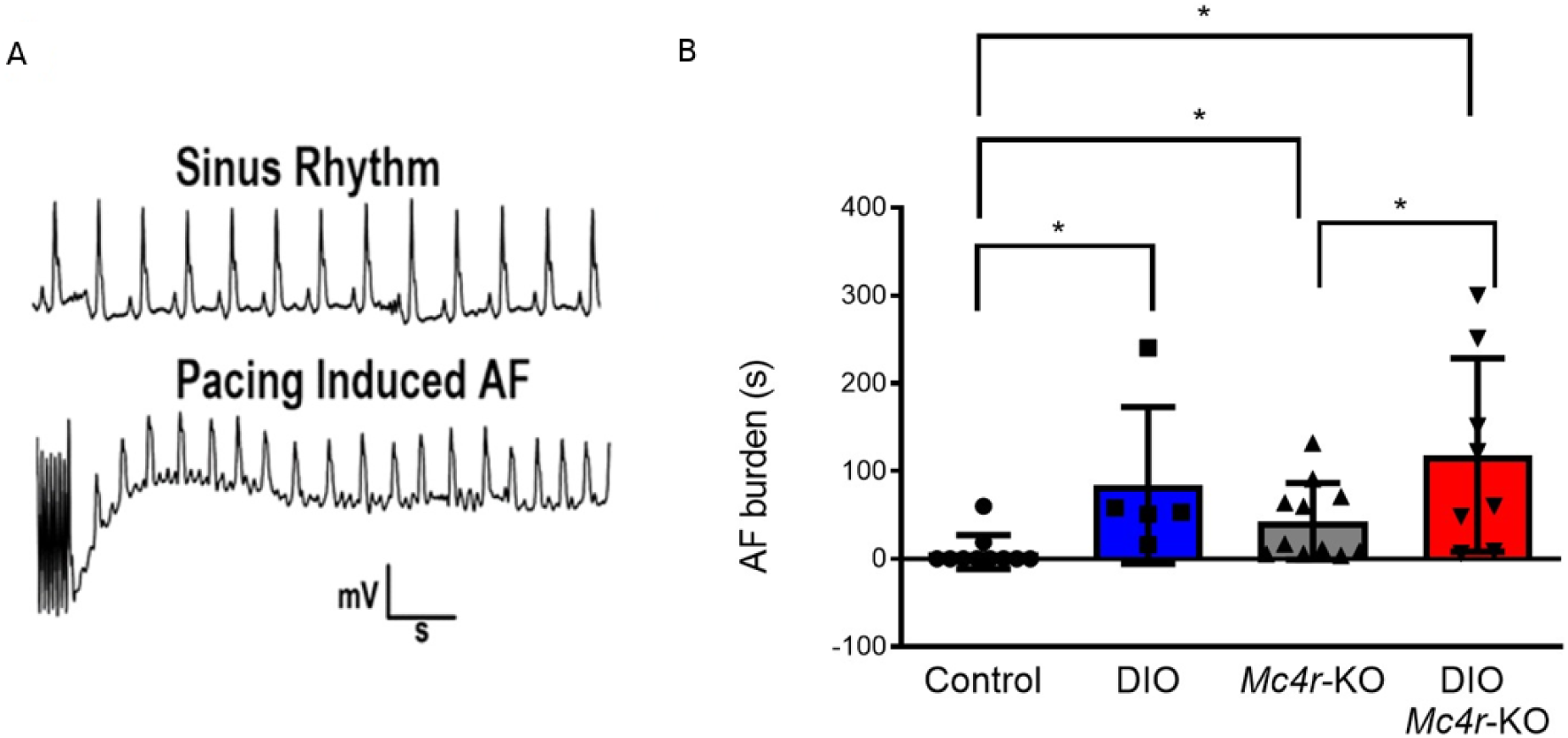
DIO *Mc4r*-KO mice exhibit increased AF burden. **(A)** Representative intracardiac electrograms showing sinus rhythm and pacing-induced AF after transesophageal burst pacing. **(B)** Quantification of pacing-induced AF burden (seconds) in Control, DIO, *Mc4r*-KO, and DIO *Mc4r*-KO mice. DIO *Mc4r*-KO mice exhibited significantly greater AF burden compared with Control, DIO, and *Mc4r*-KO mice. *\*P < 0.05, **P < 0.01 by two-tailed Mann-Whitney U test. Data are expressed as mean ± SD*.

**Figure 2.**
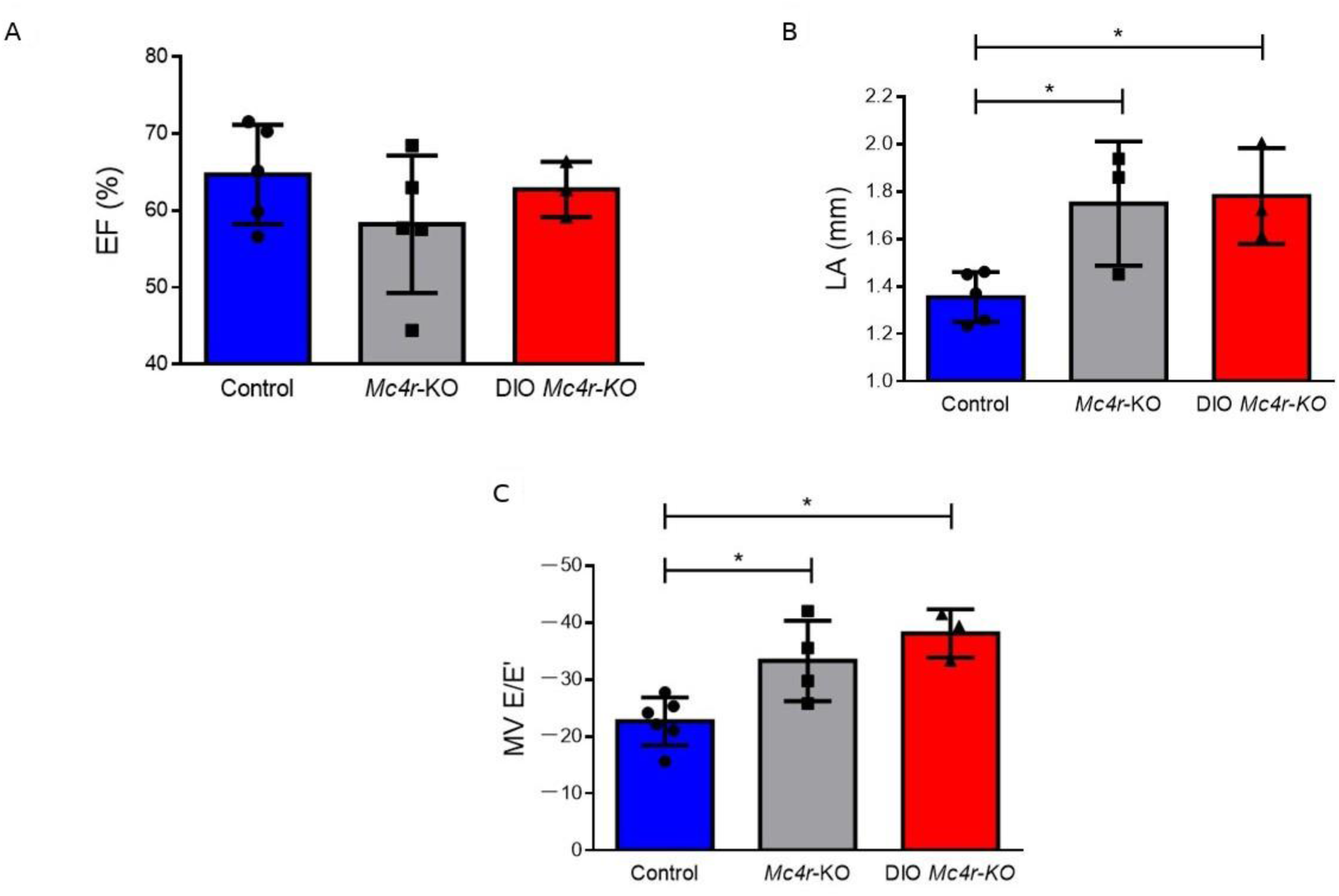
MC4R deficiency promotes left atrial dilation and diastolic dysfunction that is worsened by HFD. **(A)** Left ventricular ejection fraction (EF, %) in Control, *Mc4r*-KO, and DIO *Mc4r*-KO mice. **(B)** Left atrial (LA) dimension (mm). **(C)** Mitral valve E/E′ ratio. *Mc4r*-KO and DIO *Mc4r*-KO mice showed left atrial enlargement and elevated E/E′ compared with controls, whereas left ventricular ejection fraction was preserved across all groups. *P < 0.05 by two-tailed Mann-Whitney U test. Data are expressed as mean ± SD. n = 3–6 per group.

### Obesity induces repolarization shortening with selective triggered activity in DIO *Mc4r*-KO atrial myocytes

To determine how obesity alters atrial AP properties, we performed current-clamp recordings in isolated atrial myocytes from the Control, DIO, *Mc4r*-KO, and DIO *Mc4r*-KO mice (**Figure 3**). Representative AP traces revealed accelerated repolarization in all obese groups compared with Control mice (**Figure 3A**). Quantitative analysis demonstrated a significant reduction in action potential duration at 90% repolarization (APD90) in DIO mice relative to Control, with a similar reduction observed in *Mc4r*-KO mice (**Figure 3B**). DIO *Mc4r*-KO myocytes also exhibited shortened APD90 compared with Control, although with greater variability, consistent with heterogeneous electrical remodeling. Maximal upstroke velocity (dV/dt_max_) was significantly reduced in obese groups, with the most pronounced reduction observed in *Mc4r*-KO mice (**Figure 3C**), indicating impaired atrial excitability. Notably, spontaneous depolarizations and triggered extrasystoles were observed exclusively in atrial myocytes from DIO *Mc4r*-KO mice during paced recordings (**Figure 3D**). These events occurred in the absence of pacing stimuli and were not detected in Control, DIO, or *Mc4r*-KO myocytes.

**Figure 3.**
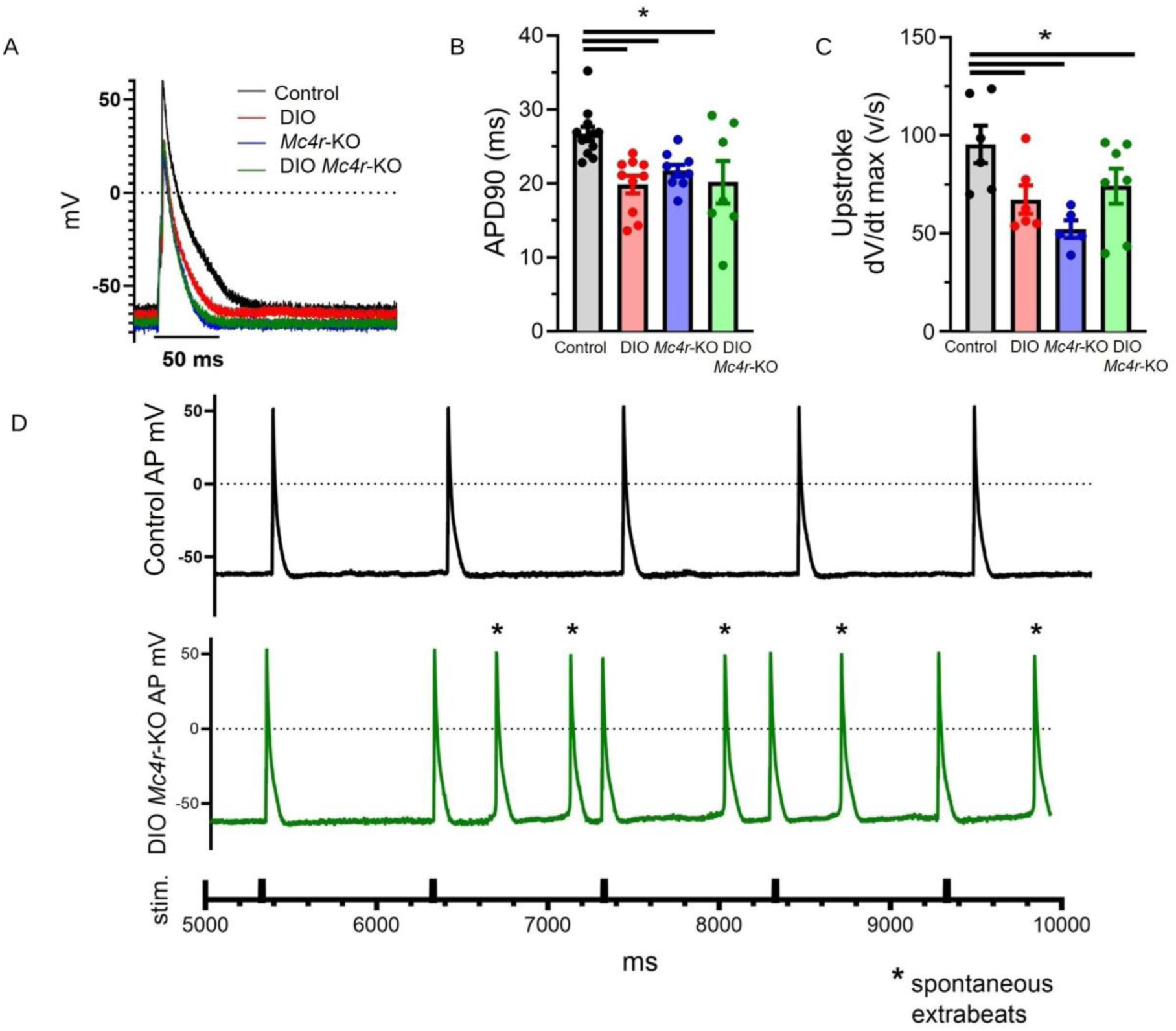
Combined genetic and dietary obesity shortens atrial action potential duration and generates spontaneous triggered activity. **(A)** Representative AP traces recorded from isolated atrial myocytes of Control, DIO, *Mc4r*-KO, and DIO *Mc4r*-KO mice elicited by 1 Hz field stimulation. **(B)** APD at 90% repolarization (APD90) across groups. **(C)** Maximal upstroke velocity (dV/dtmax) across groups. **(D)** Representative recording from a DIO *Mc4r*-KO atrial myocyte showing spontaneous depolarizations and an extrasystole during paced recordings, an event not observed in Control, DIO, or *Mc4r*-KO myocytes. APD90 was significantly shortened and dV/dtmax significantly reduced in all obese groups relative to Control. *P < 0.05, **P < 0.01, ***P < 0.001 by one-way ANOVA with Tukey’s post-hoc correction. Data are expressed as mean ± SEM. n = 5–8 cells from ≥3 mice per group.

Together, these findings demonstrate that obesity is associated with atrial repolarization shortening and reduced excitability, whereas triggered electrical activity emerges specifically in the combined genetic and dietary obesity model. This phenotype distinguishes DIO *Mc4r*-KO atrial myocytes from either condition alone and suggests that the interaction between genetic susceptibility and metabolic stress promotes a uniquely arrhythmogenic substrate.

### MC4R deficiency markedly reduces atrial sodium current density independent of diet

To assess the impact of genetic and dietary obesity on atrial sodium channel function, peak *I*_Na_ was measured in isolated atrial myocytes from Control, DIO, *Mc4r*-KO, and DIO *Mc4r*-KO mice (**Figure 4**). Representative current traces revealed a pronounced reduction in peak *I*_Na_ density in *Mc4r*-KO atrial myocytes, both under standard chow and following HFD exposure (**Figure 4A**). Quantification of peak *I*_Na_ at −55 mV confirmed that *Mc4r*-KO and DIO *Mc4r*-KO myocytes exhibited the greatest reduction in sodium current density, significantly lower than Control and DIO groups (**Figure 4B**). In contrast, diet-induced obesity alone produced only a modest decrease in *I*_Na_ relative to Control. Representative current traces further illustrate the marked attenuation of inward sodium currents in both *Mc4r*-KO groups compared with Control, with minimal additional suppression following exposure to an HFD (**Figure 4A**). Together, these findings indicate that MC4R deficiency is the primary determinant of reduced atrial sodium current density, whereas dietary obesity alone exerts only a minor effect. This genetic reduction in I_Na_ likely contributes to the impaired excitability observed in MC4R-deficient atrial myocytes.

**Figure 4.**
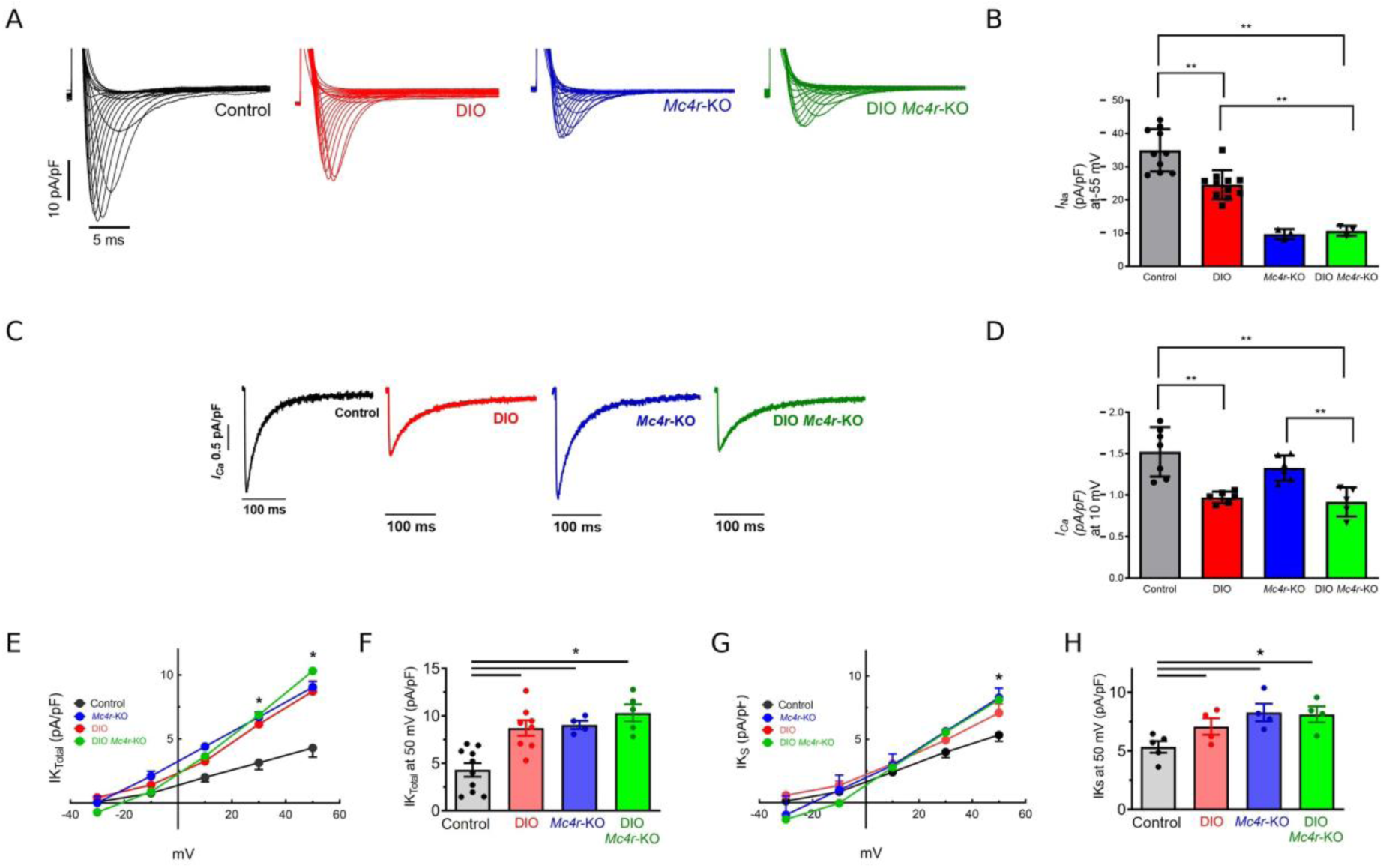
Genetic and dietary obesity produce distinct patterns of atrial ionic current remodeling. **(A)** Representative atrial sodium current (INa) traces from Control, DIO, *Mc4r*-KO, and DIO *Mc4r*-KO myocytes. (B) Peak INa density quantified at −55 mV; sodium current density was markedly reduced in both *Mc4r*-KO groups relative to Control and DIO, with minimal additional suppression by HFD. (C) Representative L-type calcium current (ICa,L) traces from the same four groups. (D) Peak ICa,L density quantified at +10 mV; calcium current density was reduced in both HFD-exposed groups and preserved in chow-fed *Mc4r*-KO myocytes. (E) Current–voltage (I–V) relationships and (F) current density at +50 mV for total outward potassium current (IK,total). (G) I–V relationships and (H) current density at +50 mV for the slow delayed rectifier current (IKs). IK,total and IKs were increased in all three obese groups relative to Control, with no significant differences among the obese groups. *P < 0.05, **P < 0.01 by one-way ANOVA with Tukey’s post-hoc correction. Data are expressed as mean ± SEM; n = 5–8 cells from ≥3 mice per group.

### DIO *Mc4r*-KO display reduced L-type calcium channel activity and altered atrial electrophysiology

We next evaluated atrial L-type calcium current (I_Ca,L_) in isolated atrial myocytes from Control, DIO, *Mc4r*-KO, and DIO *Mc4r*-KO mice. A significant reduction in I_Ca,L_ was observed only in the DIO groups (**Figure 4C, D**), while *Mc4r*-KO mice maintained normal calcium currents comparable to Control. These findings indicate that dietary obesity, rather than MC4R deficiency alone, is the primary driver of reduced atrial L-type calcium activity.

Analysis of current-voltage relationships revealed additional alterations in channel gating. *Mc4r*-KO myocytes exhibited a leftward shift in the I-V curve without a change in peak current density, suggesting modified activation properties in the absence of overt current suppression. In contrast, DIO *Mc4r*-KO myocytes demonstrated both a leftward shift and a marked reduction in peak I_Ca,L_ density, consistent with combined effects of altered channel kinetics and reduced channel activity under metabolic stress.

Together, these results show that HFD exposure suppresses atrial L-type calcium current, while MC4R deficiency modifies channel activation properties. The combined genetic and dietary obesity state, therefore, produces the most pronounced alterations in calcium channel function, contributing to the EP remodeling observed in DIO *Mc4r*-KO atrial myocytes.

### Both genetic and HFD-driven obesity cause increased atrial delayed rectifier potassium currents

To determine whether obesity alters atrial repolarizing potassium currents, we measured total outward potassium current (*I*_Ktotal_) and the slow delayed rectifier current (*I*_Ks_) in isolated atrial myocytes from Control, DIO, *Mc4r*-KO, and DIO *Mc4r-KO* mice (**Figure 4E–H**). Outward potassium current densities were increased in all obese groups compared with Control mice (**Figure 4E–H**). Quantification analysis at +50 mV revealed significantly higher *I*_Ktotal_ and I_Ks_ current densities in DIO, *Mc4r*-KO, and DIO *Mc4r*-KO atrial myocytes relative to Control (**Figure 4E–H**). Although *Mc4r*-KO and DIO *Mc4r*-KO myocytes exhibited numerically greater increases in both I_Ktotal_ and I_Ks_ compared with DIO alone, these differences did not reach statistical significance. Collectively, these findings indicate that both genetic and DIO are associated with enhanced atrial delayed rectifier potassium currents. This augmentation of repolarizing currents likely contributes to the shortening of action potentials observed in obese atrial myocytes.

### Obesity induces atrial enrichment of n-6 polyunsaturated FAs and elevates the ARA/DHA ratio in *Mc4r*-KO mice

To define obesity-associated alterations in atrial FA composition, we quantified saturated, monounsaturated, and polyunsaturated fatty acids in atrial tissue from Control, DIO, *Mc4r*-KO, and DIO *Mc4r*-KO mice (**Supplementary Figure S1**). Palmitic acid (PA) levels were comparable across groups, indicating no major differences in total saturated fatty acid abundance (**Supplementary Figure S1A**). In contrast, atrial docosahexaenoic acid (DHA) levels were significantly reduced in both *Mc4r*-KO groups, with the greatest reduction observed in DIO *Mc4r*-KO mice (**Supplementary Figure S1B**). Arachidonic acid (ARA) levels were significantly elevated in obese groups, with a stepwise increase from DIO to *Mc4r*-KO, and the highest levels were detected in DIO *Mc4r*-KO atria (**Supplementary Figure S1C**). Consequently, the atrial ARA/DHA ratio was markedly increased in DIO *Mc4r*-KO mice compared with all other groups, reflecting a pronounced shift toward an n-6 PUFA–dominant lipid profile (**Supplementary Figure S1D**). Parallel analysis of pericardial adipose tissue revealed minimal differences in PA, DHA, and ARA levels across groups (**Supplementary Figure S1E–G**). However, the ARA/DHA ratio in pericardial adipose tissue was significantly elevated in DIO *Mc4r*-KO mice, mirroring the pattern observed in atrial tissue (**Supplementary Figure S1H**).

Together, these data demonstrate that combined genetic and dietary obesity is associated with selective remodeling of atrial polyunsaturated fatty acid composition, characterized by increased ARA content, reduced DHA levels, and a significantly elevated ARA/DHA ratio. This lipidomic signature is most pronounced in the DIO *Mc4r*-KO model and distinguishes it from either genetic or dietary obesity alone.

### Transcriptomic profiling reveals maladaptive ion channel remodeling and calcium signaling suppression in DIO *Mc4r*-KO mice

To better understand the molecular basis of obesity-mediated AF susceptibility in *Mc4r*-KO mice, we performed gene ontology (GO) pathway analysis on atrial transcriptomes from Control, *Mc4r*-KO, and DIO *Mc4r*-KO mice. Notably, there was minimal overlap in upregulated pathways between the *Mc4r*-KO and DIO *Mc4r*-KO groups, suggesting divergent transcriptional remodeling. *Mc4r*-KO atria exhibited upregulation of pathways associated with adaptive or compensatory remodeling, including oxidative phosphorylation, MAPK signaling, FoxO signaling, hypertrophic cardiomyopathy, and ECM–receptor interactions, consistent with compensated structural adaptation. In contrast, DIO *Mc4r*-KO mice showed upregulation of maladaptive ion channel-related pathways, including voltage-gated and ligand-gated calcium channel activity, protein kinase C signaling, and impaired cardiac conduction (**Supplementary Figure S2**). Concurrently, DIO *Mc4r*-KO mice showed greater suppression of PI3K–Akt, calcium signaling, and insulin signaling pathways compared to *Mc4r*-KO mice, highlighting a shift away from adaptive metabolic remodeling toward electrical instability and calcium mishandling. These transcriptomic changes parallel the EP phenotype observed in DIO *Mc4r*-KO atrial myocytes, including reduced I_Ca,L_ and shortened APD in DIO *Mc4r*-KO mice. Together, these findings support a mechanistic link between transcriptional remodeling and EP dysfunction in the combined genetic and dietary obesity model.

### HDAC6 is a key upstream regulator of atrial remodeling in DIO *Mc4r*-KO mice

To identify upstream regulators of transcriptional changes in *Mc4r*-KO atria, we performed Ingenuity Pathway Analysis (IPA). The transcription factor enrichment heatmap revealed robust upregulation of developmental and cardiac transcriptional regulators (e.g., *GATA4*, *MEF2A/C/D*, *MYOCD*, *FOXO1*, and *PITX2*) in both *Mc4r*-KO and DIO *Mc4r*-KO groups compared with Control (Figure 5A). Among histone deacetylases, HDAC3, HDAC4, and HDAC5 were predicted to be inhibited across comparisons (Figure 5A), consistent with loss of repressive chromatin remodeling in both obese groups.

**Figure 5.**
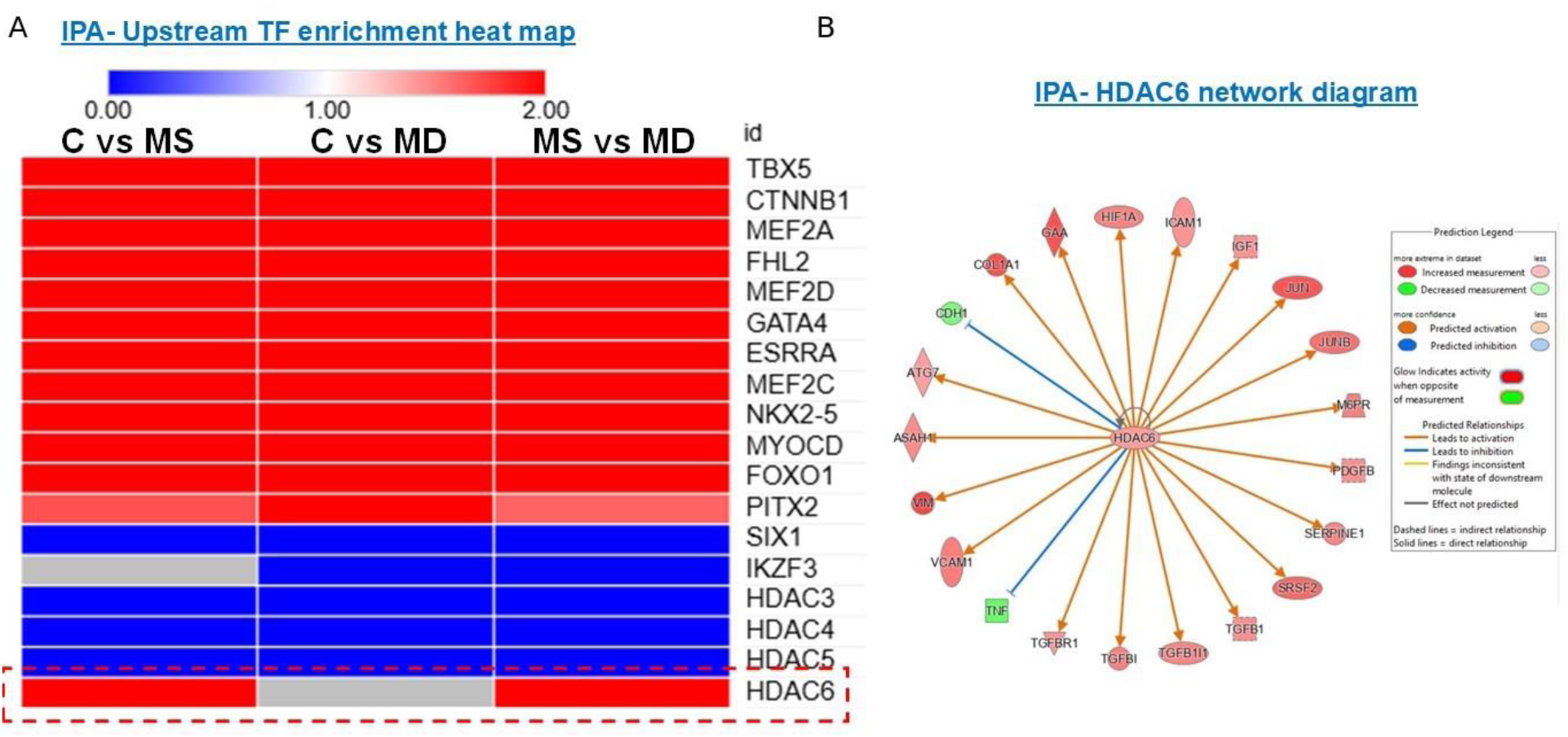
IPA predicts HDAC6 as a state-dependent upstream activator linked to inflammatory, fibrotic, and cytoskeletal stress networks. **(A)** Ingenuity Pathway Analysis (IPA) upstream regulator enrichment across the three pairwise comparisons (C vs. MS, C vs. MD, MS vs. MD; C, Control; MS, *Mc4r*-KO; MD, DIO *Mc4r*-KO), identifying predicted activated and inhibited transcription factors. Predicted activated regulators include TBX5, MEF2 family members, GATA4, ESRRA, NKX2-5, MYOCD, FOXO1, and PITX2. Among HDACs, HDAC3, HDAC4, and HDAC5 were predicted to be inhibited, while HDAC6 was uniquely predicted to be activated in the C vs. MS and MS vs. MD comparisons. **(B)** The predicted HDAC6 regulatory network encompasses downstream targets including COL1A1, TGFB1, JUN, VCAM1, and ICAM1, linking HDAC6 activation to profibrotic, pro-inflammatory, and cellular stress-response signaling. Orange nodes indicate predicted activation; blue nodes indicate predicted inhibition; color intensity reflects the magnitude of predicted activity. This network was derived from the *Mc4r*-KO vs. DIO *Mc4r*-KO differential expression comparison.

In contrast, HDAC6 was the only HDAC predicted to be activated, reaching significance in the Control vs *Mc4r*-KO and *Mc4r*-KO vs DIO *Mc4r*-KO comparisons but not in the direct Control vs DIO *Mc4r*-KO comparison (Figure 5A). Network analysis predicted that HDAC6 upregulation could drive downstream activation of pro-inflammatory, profibrotic, and oxidative stress–associated genes (e.g., *COL1A1*, *JUN*, *VCAM1*, *TGFB1*, and *ICAM1*) (**Figure 5B**). These findings implicate HDAC6 as a key transcriptional effector selectively induced in extreme obesity, potentially mediating the maladaptive atrial remodeling observed in the DIO *Mc4r*-KO model.

### Pharmacologic HDAC6 inhibition with tubastatin A reduces AF burden in DIO *Mc4r*-KO mice

To determine whether pharmacologic HDAC6 inhibition could reverse the arrhythmogenic phenotype observed in DIO *Mc4r*-KO mice, we administered tubastatin A, a selective HDAC6 inhibitor, and assessed atrial arrhythmia susceptibility by transesophageal (TE) pacing. DIO *Mc4r*-KO mice treated with tubastatin A exhibited a significant reduction in AF burden compared with vehicle-treated DIO *Mc4r*-KO controls (∼420 s vs. ∼105 s; *p*<0.01; **Figure 6**).

**Figure 6.**
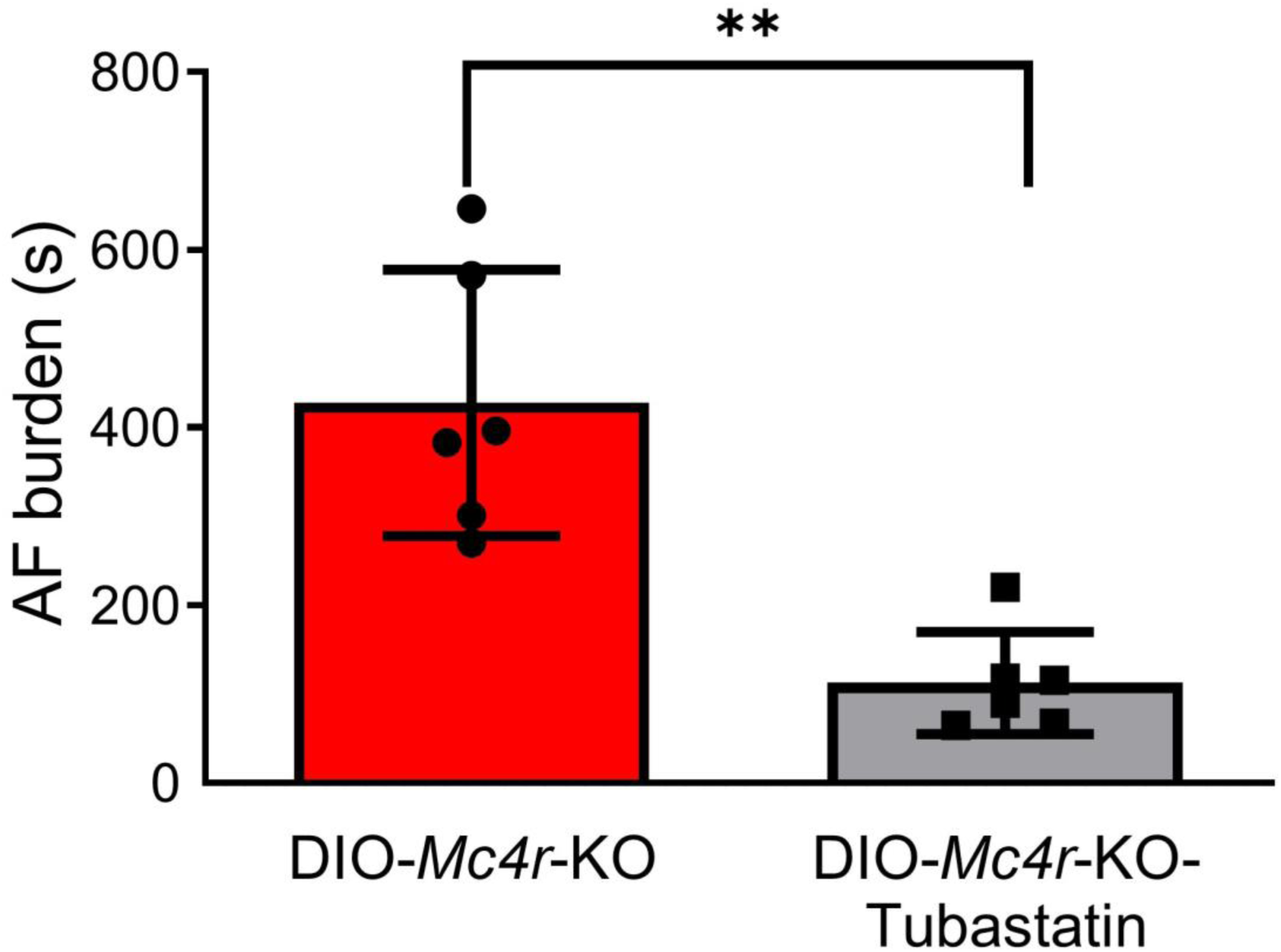
Pharmacologic HDAC6 inhibition with tubastatin A significantly reduces AF burden in DIO *Mc4r*-KO mice. Pacing-induced AF burden (seconds) in vehicle-treated DIO *Mc4r*-KO mice and DIO *Mc4r*-KO mice treated with tubastatin A (25 mg/kg/day i.p. for 4 weeks). Individual data points are shown with mean ± SEM. Tubastatin A reduced AF burden from approximately 420 s in vehicle-treated mice to approximately 105 s (*P* < 0.01, Mann-Whitney U test). \*\**P* < 0.01. n = 5–7 per group.

These findings demonstrate that HDAC6 inhibition is sufficient to substantially attenuate AF susceptibility in the combined genetic and dietary obesity model, providing in vivo validation of HDAC6 as a functionally relevant and therapeutically actionable target in obesity-related AF.

## Discussion

Obesity is a major clinical risk factor for AF, but the mechanisms through which inherited obesity interacts with acquired metabolic stress remain incompletely understood.^2, 5, 6^ Here, we show that MC4R deficiency establishes a vulnerable atrial substrate characterized by left atrial dilation, diastolic dysfunction, shortened APD, reduced excitability, and marked loss of peak sodium current. Exposure to a HFD converted this substrate into a more advanced arrhythmogenic phenotype, with substantially greater AF burden, spontaneous triggered activity, suppression of L-type calcium current, adverse atrial polyunsaturated FA remodeling, and a shift from compensatory to maladaptive transcriptional signaling. IPA identified HDAC6 as the only HDAC predicted to be activated during disease progression, and selective HDAC6 inhibition with tubastatin A markedly reduced AF burden. Collectively, these findings support a two-hit mechanism in which MC4R deficiency primes the atrium, while dietary metabolic stress unmasks an HDAC6-associated atrial-myopathic and arrhythmogenic phenotype.

The disproportionate increase in AF burden in HFD-fed *Mc4r*-KO mice relative to their chow-fed counterparts is central to this interpretation (Figure 1). HFD therefore induces a qualitatively distinct myocardial response in a genetically susceptible host, paralleling the established use of this model, in which genetic obesity sensitizes the liver to progressive steatohepatitis only upon dietary challenge.^25^ The cardiac counterpart was evident even on standard chow: left atrial enlargement and elevated E/E′ indicated early diastolic impairment that progressed further after HFD exposure (Figure 2). Previous studies have also revealed that *Mc4r*-KO mice fed standard chow display dilated cardiomyopathy.^16^ Preserved systolic function alongside increased filling pressures and atrial enlargement is consistent with early HFpEF-like remodeling, and MC4R-deficient mice have been shown to develop mitochondrial disorganization, excess ROS generation, and cardiomyopathy independently of weight-matched DIO. The transition from modest to severe AF susceptibility with HFD may therefore reflect progression from a compensated atrial substrate to atrial myopathy, rather than an isolated increment in arrhythmia trigger density.

The EP findings further distinguish this model from conventional DIO. Our previous studies showed that acquired DIO produces a predominantly redox-driven substrate characterized by reduced I_Na_ and I_Ca, L_, increased repolarizing potassium current, APD shortening, conduction slowing, and atrial structural remodeling; subsequent genetic or pharmacological inhibition of NOX2 normalized this phenotype and reduced AF through PITX2-dependent signaling.^11^ In the current model, the electrophysiological abnormalities were distributed differently between the two hits. APD90 was shortened and dV/dt_max_ reduced across obese groups (Figure 3). At the same time, *I*_K,total_ and *I*_Ks_ were increased in both genetic and dietary obesity (Figure 4E–H), providing a common mechanism for accelerated repolarization. However, peak *I*_Na_ was already profoundly reduced in chow-fed *Mc4r*-KO atrial myocytes and was minimally further suppressed by HFD (Figure 4), indicating that impaired sodium-channel reserve is primarily associated with MC4R deficiency. In contrast, *I*_Ca,L_ was preserved in chow-fed *Mc4r*-KO mice despite altered voltage dependence but was reduced in both HFD-fed groups and lowest in DIO *Mc4r*-KO myocytes (Figure 4C, D). MC4R deficiency therefore appears to establish impaired excitability, whereas HFD adds calcium-current suppression to an atrium already characterized by abbreviated repolarization. Importantly, spontaneous extra beats occurred only in DIO *Mc4r*-KO myocytes (Figure 3D), indicating that the combined model is not merely more susceptible to reentry but also develops a cellular trigger for AF initiation. This mixed substrate-and-trigger phenotype provides a plausible explanation for the marked increase in AF burden in Figure 1 and suggests that genetically mediated loss of sodium-channel reserve may also influence responses to class I antiarrhythmic drugs.

The atrial lipidomic profile provides a metabolic link between HFD and this more unstable EP state. PA abundance was comparable across groups (Supplementary Figure S1A), arguing against nonspecific saturated lipid accumulation as the primary driver. The changes were instead specific to polyunsaturated FA composition: DHA was reduced in both *Mc4r*-KO groups, ARA increased progressively across obese groups, and the ARA/DHA ratio was highest in DIO *Mc4r*-KO atria (Supplementary Figure S1B–D), with a concordant elevation in pericardial adipose tissue (Supplementary Figure S1E–H). ARA supplies omega-6–derived pro-inflammatory eicosanoids, whereas DHA fuels specialized pro-resolving mediators; an elevated ARA/DHA ratio thus signals a shift toward greater inflammatory potential and impaired resolution capacity.^26, 27^ Because PUFAs also directly influence membrane fluidity and cardiac ion-channel activity, this imbalance may additionally contribute to altered calcium handling and excitability through membrane-level effects.^26–29^ The lipidomic signature therefore provides a plausible metabolic context for the transcriptional reprogramming observed in the combined model, even if causality cannot be established from these cross-sectional data.

RNA sequencing revealed minimal overlap between the transcriptional programs of chow-fed and HFD-fed *Mc4r*-KO atria (Supplementary Figure S2). Chow-fed *Mc4r*-KO mice showed enrichment of oxidative phosphorylation, MAPK, FoxO, hypertrophic cardiomyopathy, and ECM–receptor pathways consistent with compensatory responses to chronic metabolic stress. HFD redirected this program toward voltage- and ligand-gated calcium-channel activity, PKC signaling, and impaired conduction, while suppressing PI3K–Akt, insulin, and broader calcium signaling. Rather than amplifying the baseline phenotype, HFD redirected the transcriptome from adaptation toward electrical instability concordant with the reduction in *ICa,L and emergence* of triggered activity. IPA identified activation of TBX5, MEF2 family members, GATA4, NKX2-5, MYOCD, FOXO1, and PITX2, while HDAC3, HDAC4, and HDAC5 were predicted to be inhibited (Figure 5A). HDAC6 was uniquely activated in the Control-vs.-*Mc4r*-KO and *Mc4r*-KO-vs.-DIO *Mc4r*-KO comparisons but not in the direct Control-vs.-DIO *Mc4r*-KO comparison, a stepwise pattern that reflects state-dependent pathway engagement during disease progression rather than a simple endpoint change. The predicted HDAC6 network encompassed COL1A1, TGFB1, JUN, VCAM1, and ICAM1, linking it to profibrotic, inflammatory, and oxidative stress signaling (Figure 5B).

Unlike class I and IIa HDACs that act as nuclear transcriptional repressors, HDAC6 is a cytoplasmic deacetylase that targets α-tubulin, destabilizes microtubules, and disrupts intracellular calcium trafficking and organelle organization.^23^ In a foundational experimental AF study, HDAC6 activation induced α-tubulin deacetylation in tachypaced atrial cardiomyocytes, reducing *I*_Ca,L_, shortening APD, and impairing contractile function; in vivo tubastatin A treatment protected dogs from tachypacing-induced electrical remodeling and AF.^19^ Subsequent work identified HDAC6 as central to derailed proteostasis and inflammasome-driven remodeling in AF, and HDAC6 inhibition has demonstrated benefit in HFpEF-like models through improvement of diastolic dysfunction, fibrosis, and mitochondrial abnormalities.^17, 20^ These precedents position HDAC6 activation as mechanistically coherent with the calcium-current suppression, triggered activity, diastolic dysfunction, and profibrotic transcriptional reprogramming observed in DIO *Mc4r*-KO atria.

The tubastatin A experiment translated this IPA association into direct functional evidence. Selective HDAC6 inhibition reduced pacing-induced AF burden from approximately 420 to 105 seconds in DIO *Mc4r*-KO mice (Figure 6), despite persistence of the genetic defect and HFD exposure establishing HDAC6 as functionally relevant to AF susceptibility in vivo. Viewed alongside our prior NOX2 studies, these data suggest obesity-mediated AF is not a single mechanistic entity: NOX2-dependent oxidative signaling may predominate in conventional acquired obesity, whereas HDAC6-mediated cytoskeletal, calcium-handling, and atrial-myopathic remodeling becomes particularly operative when dietary stress is superimposed on MC4R deficiency. Whether tubastatin A restores I_Ca,L_, suppresses triggered activity, or normalizes the ARA/DHA ratio and transcriptomic phenotype remains to be determined.

Several limitations warrant consideration. The global *Mc4r*-KO model precludes separation of central autonomic from direct cardiac effects of MC4R loss.^30,31^ AF susceptibility was assessed by pacing rather than continuous telemetry, and the mechanism underlying spontaneous triggered activity was not defined by calcium-transient or SR calcium-release measurements. The lipidomic findings are associative, and IPA predicts rather than directly measures HDAC6 activity; assessment of HDAC6 protein, acetylated α-tubulin, and genetic HDAC6 manipulation would substantially strengthen the mechanistic interpretation. The echocardiographic phenotype is HFpEF-like but insufficient to confirm HFpEF without invasive hemodynamic assessment.

In summary, MC4R deficiency creates an atrial substrate with impaired sodium-channel reserve and early diastolic remodeling, while HFD induces calcium-current suppression, spontaneous triggered activity, adverse PUFA remodeling, and HDAC6-centered transcriptional reprogramming. The ∼75% reduction in AF burden after tubastatin A identifies HDAC6 as an actionable mediator linking genetic and dietary obesity to atrial myopathy and AF. These findings expand the mechanistic landscape of obesity-mediated AF beyond the NOX2–PITX2 axis and nominate HDAC6 inhibition as a candidate therapeutic strategy in patients with AF driven by combined genetic predisposition and metabolic stress.

## Methods

### Animal models and diet-induced obesity

All animal procedures were conducted in accordance with protocols approved by the University of Illinois–Chicago Institutional Animal Care and Use Committee and in adherence with NIH guidelines for the care and use of laboratory animals. Male C57BL/6J mice and *Mc4r*-knockout (*Mc4r*-KO) mice, maintained on a C57BL/6J background, were obtained from The Jackson Laboratory. Mice were housed under standard conditions with 12-hour light/dark cycles and provided ad libitum access to water and food. Female mice were excluded from the study due to their known resistance to HFD-induced obesity. From 6 weeks of age, male C57BL/6J (Control) and *Mc4r*-KO mice were assigned to receive either a standard chow diet or a 60% kcal high-fat diet (Teklad TD.06414) for 20 weeks. Body weight was recorded weekly. Animals were randomized into four experimental groups: Control (chow-fed C57BL/6J), DIO (HFD-fed C57BL/6J), *Mc4r*-KO (chow-fed), and DIO *Mc4r*-KO (HFD-fed). For the tubastatin A experiment, DIO *Mc4r*-KO mice received either vehicle or tubastatin A (25 mg/kg/day, intraperitoneal injection) for the final 4 weeks of the protocol.

### Atrial arrhythmia assessment by transesophageal pacing

At experimental endpoint, AF susceptibility was assessed using transesophageal (TE) burst pacing under isoflurane anesthesia (1–2%), as previously described.^7, 11^ A 1.1Fr octopolar electrode catheter was introduced transorally and positioned in the esophagus adjacent to the left atrium. Atrial burst pacing was delivered at 50 Hz for 2 seconds and repeated over 10 trials. Electrograms were recorded for 60 seconds following each burst, and AF was defined as rapid, irregular atrial activity with loss of discrete P waves lasting >1 second. Total AF burden was calculated as the sum duration of all AF episodes per animal across the 10-trial protocol.

### Echocardiography

Transthoracic echocardiography was performed under light isoflurane anesthesia (0.5–1.5%) targeting a heart rate of 450 ± 50 bpm, using a Vevo 2100 imaging system with an MS550D transducer (FUJIFILM VisualSonics) at 40 MHz. M-mode, pulsed-wave Doppler, and tissue Doppler imaging were used to measure left ventricular dimensions, ejection fraction, mitral inflow E/A and E/E′ ratios, and left atrial dimensions. Measurements were obtained from at least three consecutive cardiac cycles and averaged.^7, 11^

### Atrial myocyte isolation

Left and right atrial cardiomyocytes were isolated using a Langendorff perfusion system. Hearts were rapidly excised after heparinization and mounted on a Langendorff apparatus. After perfusion with Ca²⁺-free Tyrode’s solution for 5 minutes, hearts were perfused with collagenase-containing solution (Worthington Type II, 0.5 mg/mL) until the tissue softened. Atria were excised, triturated, and filtered, and cells were gradually recalcified to 1.0 mM Ca²⁺. Myocytes were used for electrophysiology within 4–6 hours of isolation.^7, 11^

### Action potential recordings

Whole-cell current-clamp recordings were performed at 37°C on isolated atrial myocytes superfused with Tyrode’s solution (140 mM NaCl, 4 mM KCl, 1 mM MgCl₂, 10 mM HEPES, 5 mM glucose, 1 mM CaCl₂, pH 7.4). Patch pipettes (2–4 MΩ) were filled with internal solution containing (in mM): 130 K-aspartate, 10 KCl, 5 NaCl, 0.5 MgCl₂, 5 HEPES, 10 EGTA, 5 MgATP, 0.5 Na₂GTP (pH 7.2). ^7,11^ Action potentials (APs) were elicited by 2 ms current injections at 1 Hz. APD at 90% repolarization (APD90), resting membrane potential, maximal upstroke velocity (dV/dtmax), and AP amplitude were measured.^7, 11^ The presence of spontaneous depolarizations or triggered extrasystoles during paced recordings was noted.

### Sodium current (I_Na_) recordings

Peak INa density was measured using whole-cell voltage-clamp at 22°C to slow channel kinetics and improve resolution. Cells were superfused with a sodium current external solution containing (in mM): 20 NaCl, 120 CsCl, 1 MgCl₂, 10 HEPES, 5 glucose, 1 CaCl₂ (pH 7.4). Patch pipettes contained (in mM): 130 CsCl, 5 NaCl, 10 HEPES, 5 EGTA, 5 MgATP (pH 7.2). Cells were stepped from a holding potential of −120 mV to test potentials ranging from −90 to +40 mV in 5 mV increments. Peak I_Na_ density was extracted from the resulting current–voltage relationship, as previously described.

### L-type calcium current (I_Ca,L_) and potassium current (I_K_) recordings

I_Ca,L_ was measured at room temperature in cells superfused with Tyrode’s solution containing 30 mM tetraethylammonium to block potassium currents, with 10 mM 4-aminopyridine and 100 nM TTX to block INa and I_Kur_.^7, 11^ Cells were stepped from −50 mV to test potentials from −40 to +60 mV. Total outward potassium current (I_K,total_) was recorded using a voltage-ramp protocol from −40 to +60 mV in the presence of TTX (1 µM). The slow delayed rectifier (I_Ks_) was isolated pharmacologically using 1 µM HMR-1556, an I_Ks_-specific blocker, and calculated as the HMR-1556–sensitive component.^7, 11^ All current densities are expressed as pA/pF, normalized to cell capacitance measured by integration of the uncompensated capacitive transient.

### RNA sequencing and pathway analysis

Total RNA was extracted from snap-frozen left and right atrial tissue using TRIzol reagent (Invitrogen) according to the manufacturer’s protocol. RNA quality and quantity were verified using an Agilent Bioanalyzer. RNA-Seq libraries were prepared using the TruSeq mRNA-Seq kit and sequenced on the Illumina NovaSeq 6000 platform. Raw FASTQ files were processed using the BioJupies online RNA-Seq pipeline for differential gene expression, Gene Ontology (GO) biological process and molecular function pathway enrichment, and Kyoto Encyclopedia of Genes and Genomes (KEGG) pathway analyses. Upstream transcription factor and regulator analyses were performed using the Enrichr-KG database. Ingenuity Pathway Analysis (IPA; QIAGEN) was applied to identify upstream transcriptional regulators, construct mechanistic networks, and predict activation or inhibition states based on differentially expressed genes across pairwise comparisons (Control vs. *Mc4r*-KO; *Mc4r*-KO vs. DIO *Mc4r*-KO; Control vs. DIO *Mc4r*-KO).

### Atrial fatty acid analysis

Total lipids were extracted from snap-frozen atrial tissue and pericardial adipose tissue using the Bligh and Dyer method.^32, 33^ Fatty acid methyl esters (FAMEs) were prepared by transmethylation of the lipid extract using boron trifluoride–methanol reagent at 70°C for 60 minutes, extracted into hexane, and analyzed by gas chromatography–mass spectrometry (GC-MS). Separation was performed on a DB-23 capillary column with a temperature gradient from 150°C to 230°C. Individual fatty acids were identified by comparison with authenticated standards, and 17:0-PC and 15:0-TAG were used as internal standards. Values are expressed as percentage of total fatty acids. Specific fatty acids quantified included palmitic acid (16:0), docosahexaenoic acid (DHA; 22:6 n-3), and arachidonic acid (ARA; 20:4 n-6); the ARA/DHA ratio was calculated as a measure of the n-6 to n-3 PUFA balance, as described previously.^32, 33^

### HDAC6 inhibition

Tubastatin A (Sigma-Aldrich), a highly selective HDAC6 inhibitor (IC₅₀ ∼15 nM), was dissolved in DMSO and diluted in sterile PBS immediately before administration. DIO *Mc4r*-KO mice received tubastatin A at 25 mg/kg/day by intraperitoneal injection for 4 weeks. Vehicle-treated DIO *Mc4r*-KO mice received an equivalent volume of DMSO/PBS. At study endpoint, AF susceptibility was assessed by TE pacing as described above.

### Statistics

Data are expressed as mean ± SEM unless otherwise stated. Comparisons between two groups were performed using an unpaired two-tailed Student’s t-test. For comparisons across three or more groups, one-way ANOVA with Tukey’s post-hoc correction was used for normally distributed data; the Kruskal-Wallis test with Dunn’s correction was applied when normality assumptions were not met. AF incidence was compared using Fisher’s exact test. AF burden and echocardiographic parameters were compared using the two-tailed Mann-Whitney U test. For fatty acid data, statistical significance was determined by one-way ANOVA with Tukey’s correction. All analyses were performed using GraphPad Prism (version 10); *P* < 0.05 was considered statistically significant.

### Study approval

Animal studies were conducted under protocols approved by the University of Illinois–Chicago Institutional Animal Care and Use Committee (ACC), in accordance with NIH guidelines for the care and use of laboratory animals.

## Author contributions

A.S. and D.D. conceived and designed the study, with M.M. contributing to the initial planning of the manuscript. A.S., J.D., M.A.P., H.C., A.B., A.O., M.B., and J.J. performed experiments and acquired data. L.H. performed patch clamp experiments. S.D. performed and analyzed the fatty acid measurements. A.S., S.G.O., and D.D. analyzed and interpreted the data. A.S. and D.D. wrote the manuscript. All authors reviewed and approved the final manuscript.

## Data availability

The RNA sequencing data generated in this study will be deposited in the NCBI Gene Expression Omnibus (GEO), and the accession number will be provided prior to journal publication. Electrophysiological, echocardiographic, and fatty acid data supporting the findings of this study are available from the corresponding author on reasonable request.

## Use of generative artificial intelligence

The authors used a generative artificial intelligence assistant (Claude, Anthropic) during preparation of this manuscript for correction of grammatical and typographical errors and language editing. No generative artificial intelligence tool was used to generate, analyze, or alter any primary data, measurements, or statistical results, and no tool contributed to the design of the experiments or to the interpretation of the findings. All authors reviewed and verified the full content of the manuscript and take full responsibility for its accuracy and integrity.

