## Supplementary figures for "MC4R Deficiency Unmasks HDAC6-Mediated Electrophysiological and Transcriptional Remodeling in Obesity-Induced Atrial Fibrillation"

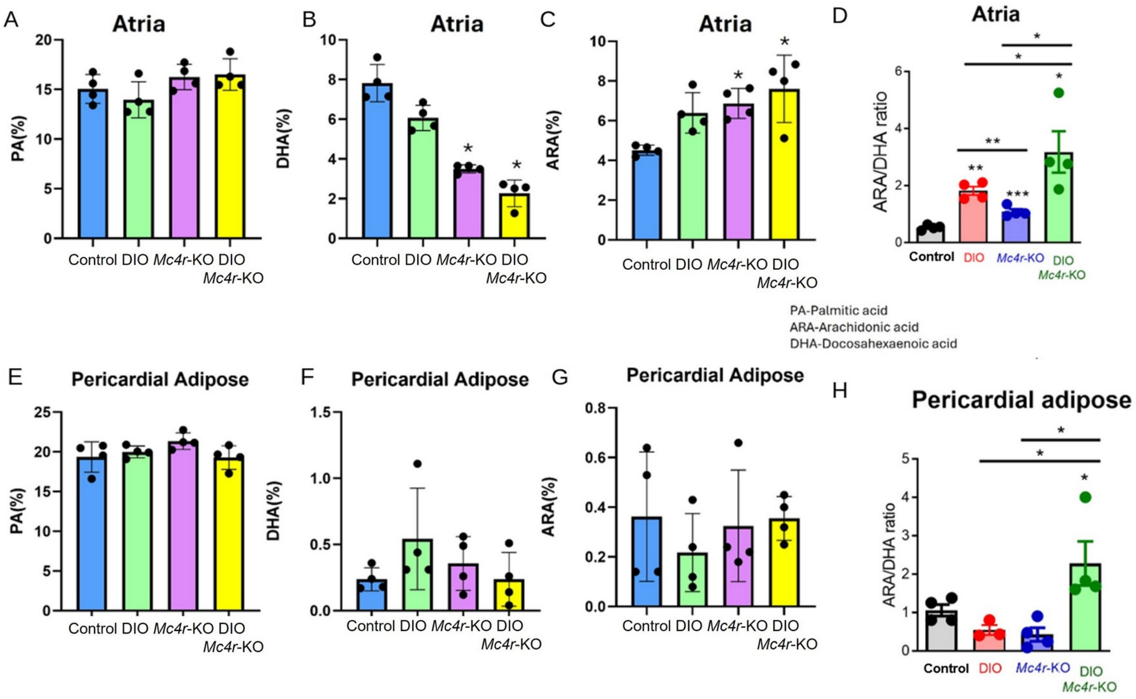


**Supplementary Figure S1. Combined genetic and dietary obesity remodels atrial polyunsaturated fatty acid composition toward an n-6–dominant, pro-inflammatory profile.**

Fatty acid composition of atrial tissue and pericardial adipose tissue was determined by GC-MS following Bligh-Dyer lipid extraction. (A) Atrial palmitic acid (PA; 16:0) content as a percentage of total fatty acids across Control, DIO, *Mc4r*-KO, and DIO *Mc4r*-KO groups. (B) Atrial docosahexaenoic acid (DHA; 22:6 n-3) content. (C) Atrial arachidonic acid (ARA; 20:4 n-6) content. (D) Atrial ARA/DHA ratio. (E–H) Corresponding fatty acid values in pericardial adipose tissue: PA (E), DHA (F), ARA (G), and ARA/DHA ratio (H). Atrial DHA was reduced in both *Mc4r*-KO and DIO *Mc4r*-KO groups, ARA increased progressively across obese groups, and the ARA/DHA ratio was highest in DIO *Mc4r*-KO atria. Pericardial adipose tissue showed a concordant but less pronounced elevation in the ARA/DHA ratio. $*P < 0.05$, $**P < 0.01$ by one-way ANOVA with Tukey's post-hoc correction. Data are expressed as mean ± SEM. $n = 4$ per group.

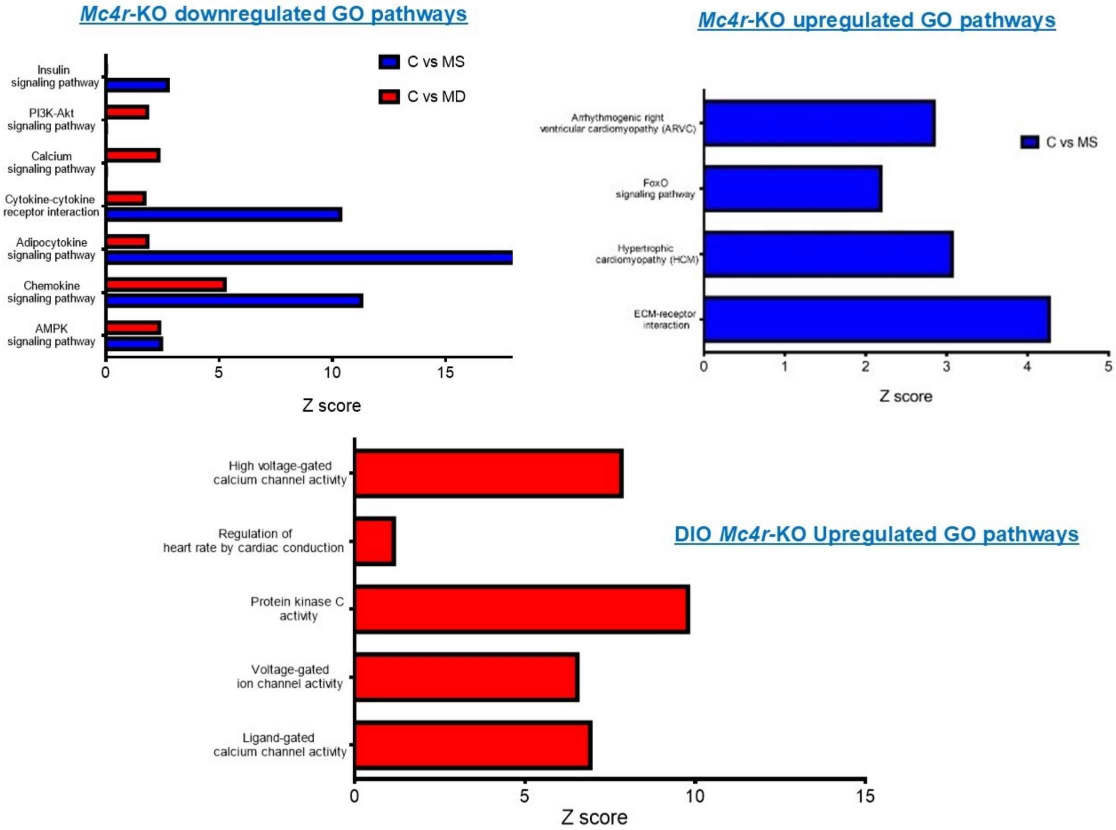


**Supplementary Figure S2. RNA sequencing reveals HFD redirects atrial transcriptome from compensatory adaptation to maladaptive calcium and conduction signaling in *Mc4r*-KO mice.**

Gene Ontology (GO) biological process pathway enrichment (Z scores) from RNA-Seq analysis of atrial tissue across pairwise comparisons: Control vs. *Mc4r*-KO (C vs. MS) and Control vs. DIO *Mc4r*-KO (C vs. MD). Chow-fed *Mc4r*-KO atria showed enrichment of oxidative phosphorylation, MAPK, FoxO, and extracellular matrix–receptor pathways. HFD in *Mc4r*-KO mice shifted the transcriptome toward pathways associated with voltage- and ligand-gated calcium-channel activity, protein kinase C signaling, and impaired cardiac conduction, with concurrent suppression of PI3K–Akt, insulin, and global calcium signaling.
